# Bridging the gap between phage research and clinical application: Phage - dynamic entities through a static lens

**DOI:** 10.64898/2026.12.18.774798

**Authors:** Patryk Smorowinski, Maha Albur, Martha Clokie, Melissa Haines, Andrew Millard, Alasdair Macgowan, Marie Attwood

**Affiliations:** North Bristol NHS trust, Bristol, United Kingdom; Becky Mayer Centre for Phage research, Leicester, United Kingdom

## Abstract

**Background:** Antibiotic development initially relies on standardised susceptibility testing to generate minimum inhibitory concentrations (MICs) that inform Time Kill Curve (TKC) assays and pharmacokinetic/pharmacodynamic (PKPD) evaluations. Bacteriophages replicate within susceptible hosts, so exposure is non-linear and host dependent. We challenged a classical single static endpoint for phage evaluations as a sole predictor phage efficacy. Phage susceptibility tests; Efficiency of plating (EOP), phage MICs (PMICs), and phage-antibiotic combination assay (PACA). These static assays were compared against preliminary and complex dynamic evaluations systems.

**Methods:** A previously characterised cocktail of three lytic phage (UP17, JK08, 113; in a 1:1:1 ratio) was tested against three clinical Escherichia coli isolates (A1850, OXA-48/ESBL; B0082 ESBL and C0361, ESBL). Evaluation progressed from static EOP, PMIC based on microbroth dilution methodology, including phage and meropenem combination assays, to optical density (OD) infection curves and CFU TKCs (MOI 0.0001–1) for basic pharmacodynamic assessment. Then finally to complex dilutional in vitro model (IVM) simulations, where 3 meropenem concentrations were simulated Q8H (concentrations 2g, 0.1×2G and 0.01×2G) over 24–72 h. Activity was quantified as cumulative area under the bacterial kill curve (AUBKC).

**Results:** EOP and PMIC results did not consistently predict dynamic outcomes for all isolates tested. A1850 was inhibited in the static assay yet showed no reduction in bioburden by TKC or in the IVM, categized as indifferent interactions. B0082 static tests showed possibility of phage infection, however preliminary pharmacodynamic tests proved increased kill trends, with further reduction achieved by repeat Q24H or Q48H phage dosing and by combination with meropenem, retained at subtherapeutic exposures (positive interaction). C0361 was unaffected by phage alone, but combination activity was dose dependent and could result in antagonism.

**Conclusions:** Static phage susceptibility testing alone is an unreliable predictor of efficacy. We propose categorising phage bacterial interactions as positive, indifferent or potentially antagonistic. There is a value in evaluating candidates dynamically, to ascertain optimisation of potential dosing regimens and to provide evidence for dose justification for regulatory authorities.

## Background

Since the discovery of antibiotics, evaluations have been implemented to ensure the likelihood of therapeutic success. The standardisation of antibiotic susceptibility testing (AST) by ISO standards establishes acceptable performance criteria from which minimum inhibitory concentrations (MICs) are determined. MIC values have a well-recognised clinical application i.e. selection of appropriate antibiotic treatment (EUCAST, 2025). Additionally, MICs are of use as markers of efficacy of a novel compound following the drug development pipeline (Gadiya et al., 2025; Morrissey et al., 2024).

*In vitro* techniques are an essential part of preclinical assessment of novel therapeutic agents. MICs are often used to inform time kill curve (TKC) evaluations and are crucial for profile generation and determination of pharmacodynamic indices, which ultimately informs dose. The determination of a dosing regime in turn is a crucial step in the pathway towards dynamic evaluation performed *in vivo* and *in vitro* models (IVMs). IVMs have been the cornerstone in validation and exploration of novel antimicrobials with great success (Carson et al., 2024; Noel et al., 2024; Van Den Berg et al., 2025).

Due to the rise of antimicrobial resistance (AMR) and the lack of novel antibiotic classes available for clinical use, there has been a renewed interest in novel therapies, as doses of antimicrobials can only increase so far before toxicity renders them non-viable.

Bacteriophage (phage) therapy is one such alternative. Phages have been used for a long period, being especially popular in regions of the former USSR. The George Eliava Institute (Eliava Phage Therapy Centre) in Georgia, recognised as being the oldest and most established world leader in phage research and application (Chanishvili et al., 2022). However, there is still no clear route to disseminate phage therapy globally. The global regulation of phage therapy is a complex and rapidly evolving area in part due to the intersection of disciplines, which results in a lack of key evidence, i.e. pharmacokinetic data. It is also difficult to standardise therapeutic application due to the dynamic nature of phage biology. This contrasts with antibiotics, whose exposure declines predictably from a known dose according to established pharmacokinetics and can be tracked reliably. Antibiotic concentrations are not fixed; the substantive difference is that phage can replicate within susceptible bacteria, so phage exposure may fluctuate, including rising as well as falling concentrations.

Phages are often administered in cocktails (more than one type of phage) which infect, replicate and/or evolve to produce more progeny. Lytic phages are preferred over temperate phages for clinical applications. The successful replication cycle of a lytic phage culminates in bacterial death, simplifying the expected pharmacokinetics.

Temperate phage may alternate their replication cycles to either follow a lytic pathway or a lysogenic pathway. Lysogeny has inherent risks such as driving horizontal gene transfer, causing dissemination of toxin-production and antimicrobial resistance genes throughout a population (Borodovich et al., 2022; Khalil et al., 2016). It further complicates the expected pharmacokinetics (PK) and dynamics (PD) due to uncertainty of whether a bacterial population is infected and will be lysed or whether the phage integrates more permanently within its host’s genome leading to a reduction of bactericidal activity.

Critical parameters for phage pharmacodynamics are burst size and latent period. Burst size refers to the gross number of progeny virions released from a single bacterium followed by a successful phage infection cycle. A large burst size will result in production of a great number of progeny, causing an exponential increase in virion number, while a small burst size will generate a more gradual increase in virion number. The latent period is the duration of time it takes from adsorption to release of progeny. Combined importance of these two parameters provides insight to phage propagation efficiency.

Unlike antibiotics PK typically declines in concentration (due to a variety of factors including half-life and protein binding), successful phage infection kinetics (PK) potentially increases in concentration. A short latent period enables rapid turnover of generations of phage progeny, acceleration of infection cycle, whilst longer latent periods slow this process. These parameters drive the fluctuations in free phage in the environment based on the availability of compatible host bacteria. Ideally, clearing afflicting strains rapidly and returning a patient to health.

The critical point is that both antimicrobial PK and phage PK can be measured within an *in vitro* system, providing foundational data for understanding their dynamics before applying novel therapies in wider applications. Emphasis on dynamic antimicrobial PK and phage PK are dependent on both the host and environmental conditions. Due to replication amplifying phage numbers in a host-dependent way, phage exposure is non-linear, which is one reason a single static endpoint determination is a poor predictor of the phage dynamics. Even when phage biology is assessed using standard microbiology methods, like determining Phage Minimum Inhibitory Concentrations (PMIC) via microbroth dilution, where the titre dilution series take on a base 10 concentration gradient to determine inhibition (Attwood et al., 2024). The translation of these common lab-based techniques does not necessarily result in predictive success when studied in more complex models which will be further explored in this manuscript. Assessment of entities that change rapidly, such as phages, demands more than a single snapshot. A time dependant measurement alone cannot capture predicative trends. It is our belief that this type of evaluation requires a more nuanced, dynamic approach which incorporates fresh, research driven perspective and embraces complexity.

Assessment of bacterial-phage interaction will compare typical phage biology techniques and more rigorous pharmacodynamic observations. Phage concentrations tracked by utilizing Efficiency of Plating (EOP) methodologies. Time Kill Curve (TKC) evaluations via initial infection curve (IC) analysis (through optical density measurement) followed by confirmatory CFU/mL simulations provide evidence generated data which directly informs complex in vitro modelling system design. Considerations have been made for the following dynamics-stemmed characteristics when evaluating a phage’s efficacy: specific phage-bacterium compatibility, and importantly, the timing of antibiotic plus phage dose, (which can differ depending on a bacterial strain basis).

In this manuscript, we describe some exemplar methods which could be applied to assess bacteria-phage interactions from a pharmacodynamics point-of-view and the clinical relevance of these approaches.

## Materials and methods

### Bacteria, antibiotics and media

Bacterial strains: three clinical *E. coli* strains have been selected from the Severn Infection Sciences laboratory collection: A1850 (OXA-48, ESBL), B0082 (ESBL), C0361 (ESBL). The antibiograms of each strain are shown in the supplementary material Table S1. The antibiotic used in all phage-antibiotic combinations was meropenem (Sigma-Aldrich). The medium used for PMIC and phage-antibiotic combination assays, TKC and IVM determination was Mueller-Hinton broth II (BD 212322). Medium used for phage propagation challenge strains was Mueller-Hinton agar (Oxoid PO0152A).

### Efficiency of Plating

This method has been previously described by Kutter (2009);5 mM calcium chloride was supplemented to the 0.5% (w/v) LB agar for the E. coli and Shigella phages. Plaques on each plate were counted and the relative EOP was given as the ratio between the phage titre in pfu/ml (plaque forming units/ml) for the test host strain and the titre of the propagating host strain. Propagating host for phages UP17, JK08 and 113 was E. coli MH10.

### Infection curve via optical density measurements

Infection curves were performed in 96-well microtiter plates(Corning 96 well plate, 3596, SLS) with a total culture volume of 200 µL (5.5×10^5^ CFU/mL). The duration of simulations was up to 24 hours, with hourly readings taken. An absorbance-based plate reader (Accuris SMARTREADER 96-T, MIC1202, SLS) using a 600 nm filter. Plates were incubated at 37°C, under aerobic conditions, statically for the duration of the experiment.

### Bacterial killing curves

Bacterial time kill curves (TKC) were performed in 10 mL glass universal vessels providing sufficient nutrients to perform simulations of up to and including 24 hrs. Viable counts were determined using a spiral plater (Don Whitley, Shipley, UK). Aliquots were plated onto Mueller-Hinton agar plates (Fisher Scientific™, UK) for determination of viable counts (CFU/mL). The minimum level of bacterial detection was 1.0 × 10^2^ CFU/mL. The aliquots were taken hourly from time point 0 to 8 and then at 24-hours. Plates were incubated at 37oC, under aerobic conditions for 18-20 hours. All experiments were performed in triplicate in line with previous work by Attwood et al., 2023; Noel et al., 2024.

### In vitro pharmacokinetic model

An *in vitro* one-compartment pharmacokinetic model (IVM, Electrolab, Tewkesbury, UK) was used to simulate the target phage concentration at the site of infection (rather than phage oral dose titre), specifically mean free-phage concentrations associated with experimental doses of phage retrieved in poultry (Lorenzo-Rebenaque et al., 2021), Figure 1.

**Figure 1.**
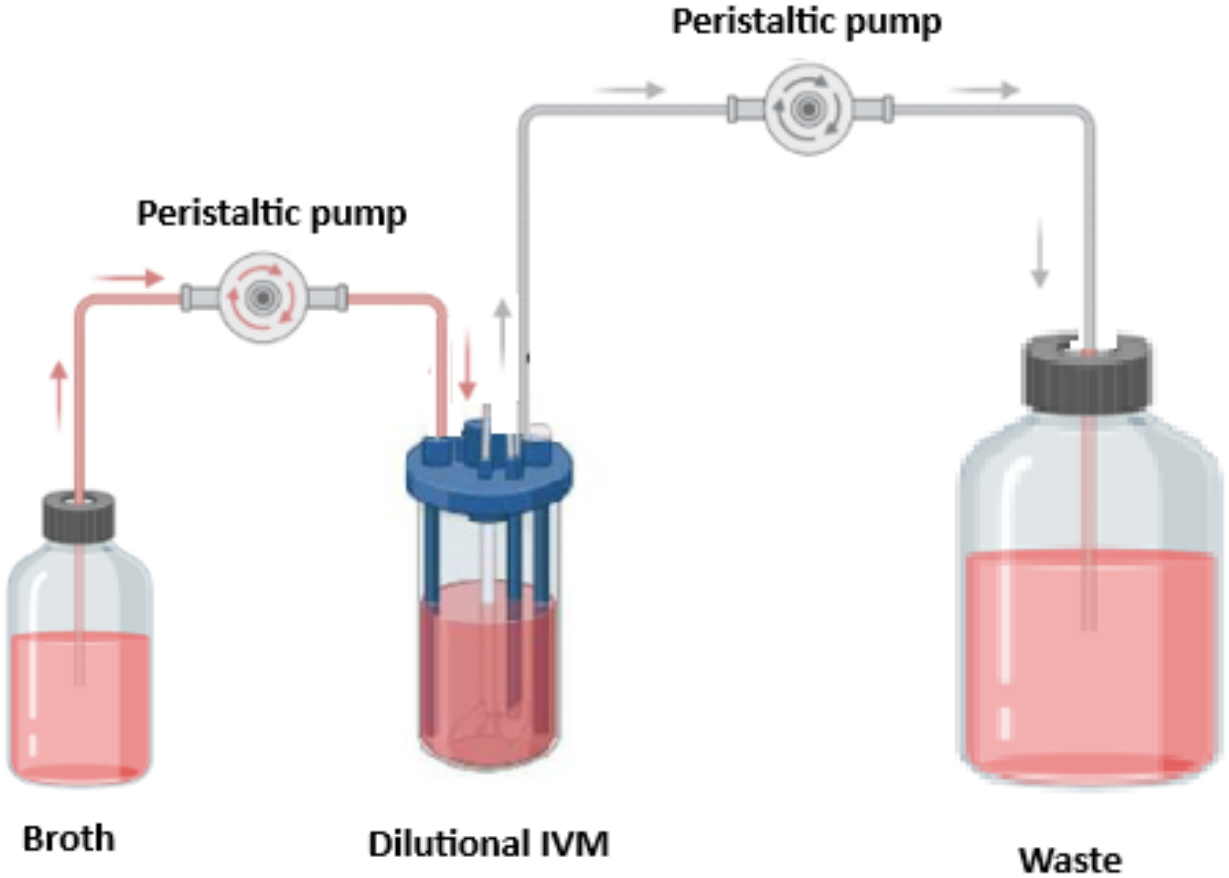
The typical IVM set up, comprising of central chamber and peristaltic pumps both supplying broth and removing broth.

The meropenem dose was based on high dose treatment and known human pharmacokinetics simulated: 2 grams bolus every 8 hours (Q8H). The central culture chamber was inoculated to reach a bacterial concentration of 1.5 × 10^6^ CFU/mL. This is connected to a main reservoir via silicone tubing to ensure nutrient addition, mimic PK antibiotic administration and degradation related to half-life. Flow rates were determined by the speed of a peristaltic pump. A second peristaltic pump was used, which was connected to a waste vessel via silicone tubing to ensure the volume of the central chamber remained constant. The temperature was maintained at 37°C and the broth was constantly agitated. Aliquots were obtained from the central chamber at hourly timepoints 0 to 8 hr and then every 24 hrs until the end of the simulation. Administration of phage and antibiotic during simulations was by bolus injection against three clinical *E. coli* strains and all experiments were performed in triplicate. Previous work has determined that washout is not a factor despite antibiotic profiles with short half-lives. The Dalhoff *et al* manuscript evaluated eight in vitro pharmacodynamic models of infection against gram-negative and gram-positive bacteria. This study concluded that washout of bacteria had a negligible impact on the antibacterial actives measured. Specifically, area under the bacterial kill curve, single point kill rate and time to 3 log reduction of inoculum.

### Pharmacokinetics of antibiotic

The half-life used for meropenem was one hour. The simulations featured a meropenem dose in line with the increased exposure dose defined by EUCAST; which was equivalent to 2-grams (2G Q8H). We also evaluated sub-therapeutic meropenem concentrations which was equivalent to one tenth and one hundredth of the aforementioned dosing regime. Administration of meropenem was performed by bolus injection for all concentrations Q8H.

### Phages and E. coli host strains

Phages: JK08, 113, UP17 and respective host strains *E. coli* MH10, *Shigella flexneri* B31 and *E. coli* EA2 were used, previously utilised by Haines et al., 2021. Accession numbers respectively: ERS3957427, ERS3957428, and ERS3957426. All three phages are classified as lytic. JK08, 113 and UP17 were combined as a cocktail at a ratio of 1:1:1 at equal individual titre for each constituent. Bacterial challenge strain colonies were sub-cultured on Mueller-Hinton agar PO0152A (Fisher Scientific™, UK) and grown overnight at 37°C aerobically.

### Phage propagation and titration

To prepare liquid culture, host strain colonies were inoculated into Mueller-Hinton II cation-adjusted broth BD 212322 (Fisher Scientific™, UK) and grown for 4 hours at 37°C, agitated at 200 rpm. Phage propagation was performed by combining phages JK08, 113 and UP17 with the appropriate host strain at a minimum 1.0 × 10^5^ PFU/mL. Bacteria/phage mixed cultures were incubated at 37°C at 200 rpm for 18.0 ± 2 hours. Phage lysates were centrifuged for 15 min at 2683 × g (Eppendorf 5810 R, swinging bucket rotor) and the supernatant was filtered using 0.2-micron pore size filters to remove bacterial debris. Phage titre was determined by serial dilution using 0.85% saline solution and enumerated by spot plaque assay (Haines et al., 2021). Phage stocks were stored at 4-8°C until use and appropriate dilutions were performed as required.

### Phage dynamic assays

Both phage TKC and IVMs were performed utilising the methods designed for small molecule antimicrobials, with the input phage cocktail dose expressed as an initial input multiplicity of infection (MOI), the ratio of phage to bacteria at the point of dosing, i.e. 1 PFU/mL to 1 CFU/mL = MOI 1. Quoted titres are the total cocktail titre, each of the three phages contributing one third. Acknowledgment that MOI at the start of the experiment refers to initial ratio of phages to bacteria at T0 only. Tracking of phages throughout the duration of the TKC experiments was performed, and can be seen in supplementary material graphs S5-S7. In vitro modelling PK data was performed phage 113 only as for this phage cocktail phage proliferation appears to be similar for all phages. This data can be seen in supplementary figure x2 There is acknowledgement this may be different for other phage cocktail combinations.

TKC assays were performed with MOI 0.0001, 0.001 0.01, 0.1, and 1 equivalent to 1.5×10^2^, 1.5×10^3^, 1.5×10^4^ 1.5×10^5^ and 1.5×10^6^ PFU/mL respectively. IVMs used a fixed initial input MOI of 0.0001, equivalent to 1.5 × 10^2^ PFU/mL against a starting inoculum of 1.5 × 10□ CFU/mL (ratio 1:10,000, phage :bacteria).

### Graphing and statistical analysis

Graph generation and AUC calculation were performed with standard GraphPad Prism 10 for Windows 64-bit version 10.6.1(892) package. Area under the bacterial kill curve (AUBKC) was obtained by trapezoidal integration of log□ □ CFU/mL against time over 0-3, 0-6, 0-24, 0-48, 0-72 hours. All data is reported as cumulative AUBKC throughout; all AUBKC panels share a common integration interval and axis scale. All simulations were performed in triplicate, and comparisons between dosing strategies and between phage-antibiotic combinations were made by Brown-Forsythe ANOVA when data is non-normal; Welch ANOVA has been used if approximately normal but variance is unequal. Significance taken as P <0.05. For combination experiments, synergy is defined as a reduction in AUBKC of the combination relative to the more active single agent, antagonism as an increase in AUBKC relative to the more active single agent, and indifference as no difference from the more active single agent, in each case against the single-agent controls run in the same simulation. All data can be found in supplementary tables S2-4

## Results

The following data represents the adaptation of a pathway developed by our Bristol Centre for Antimicrobial Research and Evaluation (BCARE) to progress small molecule antimicrobials from AST assays to dynamic dilutional in-vitro PKPD simulation to guide dosing in animal or early human clinical trials.(Noel et al., 2024) The phage cocktail used throughout is an existing, previously characterised preparation of three lytic phages: UP17, JK08 and 113 (accessions ERS3957426, ERS3957427 and ERS3957428), combined at equal titre and described by Haines et al., 2021. Static susceptibility of the three clinical isolates to the cocktail and to its individual components was established first, before progression to dynamic evaluation.

Table 1 shows that the cocktail inhibits two of the three isolates in a static assay. In Table 2, the meropenem MIC determined in the presence of a fixed phage dose is compared with the meropenem MIC alone. A1850 increased twofold, from 4 to 8 mg/L (1 doubling dilution). B0082 fell by at least 120-fold, from 0.12 mg/L to below the lowest concentration tested (≥7 doubling dilutions); the true value is unknown because the result lay below the range of the assay. C0361 fell 67-fold, from 8 to 0.12 mg/L (6 doubling dilutions).

**Table 1.** Phage MIC of strains A1850, B0082, C0361. Single phage as well as phage cocktail comparison against each challenge strain performed in triplicate via microbroth dilution. Phage cocktail consisted of an equal ratio (1:1:1) of phage UP17:JK08:113 respectively.

| **Strain** | **Enzyme** | **Ref ID** | Single phage (PFU/mL) |  |  | Phage cocktail |
|  |  |  | **UP17** | **JK08** | **113** | **01:01:01** |
|---|---|---|---|---|---|---|
| *E. coli* | OXA-48,ESBL | **A1850** | >1x10<sup>8</sup> | 1x10<sup>7</sup> | 1x10<sup>7</sup> | 1x10<sup>6</sup> |
| *E. coli* | ESBL | **B0082** | 1x10<sup>8</sup> | 1x10<sup>5</sup> | 1x10<sup>6</sup> | 1x10<sup>8</sup> |
| *E. coli* | ESBL | **C0361** | >1x10<sup>8</sup> | >1x10<sup>8</sup> | >1x10<sup>8</sup> | >1x10<sup>8</sup> |

**Table 2.** Phage-antibiotic combination assay of strains A1850, B0082, C0361. Meropenem dilution concentrations: 0.001, 0.015, 0.12, 0.25, 0.5, 1, 2, 4, 8, and 16 mg/L. Each dilution contained a fixed 5.5×10^4^ PFU/mL phage concentration either as an equal ratio cocktail or individually. The series does not follow a uniform doubling pattern across its entire range. Specifically, the intervals from 0.001 to 0.015 mg/L and 0.015 to 0.12 mg/L represent approximately 15-fold and 8-fold increases, respectively. The series only transitions to doubling from 0.12 mg/L and above, to emphasize the pronounced effects of phage addition.

| **Strain** | **Enzyme** | **Ref no** | Phage dose 5.5x10<sup>4</sup> PFU/mL |  |  |  | **Meropenem MIC (mg/L)** |
|  |  |  | Single phage plus meropenem (mg/L) |  |  | Phage cocktail plus meropenem (mg/L) |  |
|  |  |  | **UP17** | **JK08** | **113** | **01:01:01** |  |
|---|---|---|---|---|---|---|---|
| *E. coli* | OXA-48, ESBL | **A1850** | 4 | 4 | 4 | 8 | 4 |
| *E. coli* | ESBL | **B0082** | 0.12 | <0.001 | 0.12 | <0.001 | 0.12 |
| *E. coli* | ESBL | **C0361** | 0.12 | 0.12 | 0.12 | 0.12 | 8 |

The Figure 2 data above show no observed bacterial reduction for either dynamic method. Figure 2 highlights the importance of incorporating at least one pharmacodynamic evaluation system alongside other screening techniques when assessing phage cocktails, as PMIC data alone would suggest some inhibition of A1850 growth to be expected (Table 1). To validate these findings, dynamic *in vitro* modelling simulations were conducted using various dosing strategies.

**Figure 2.**
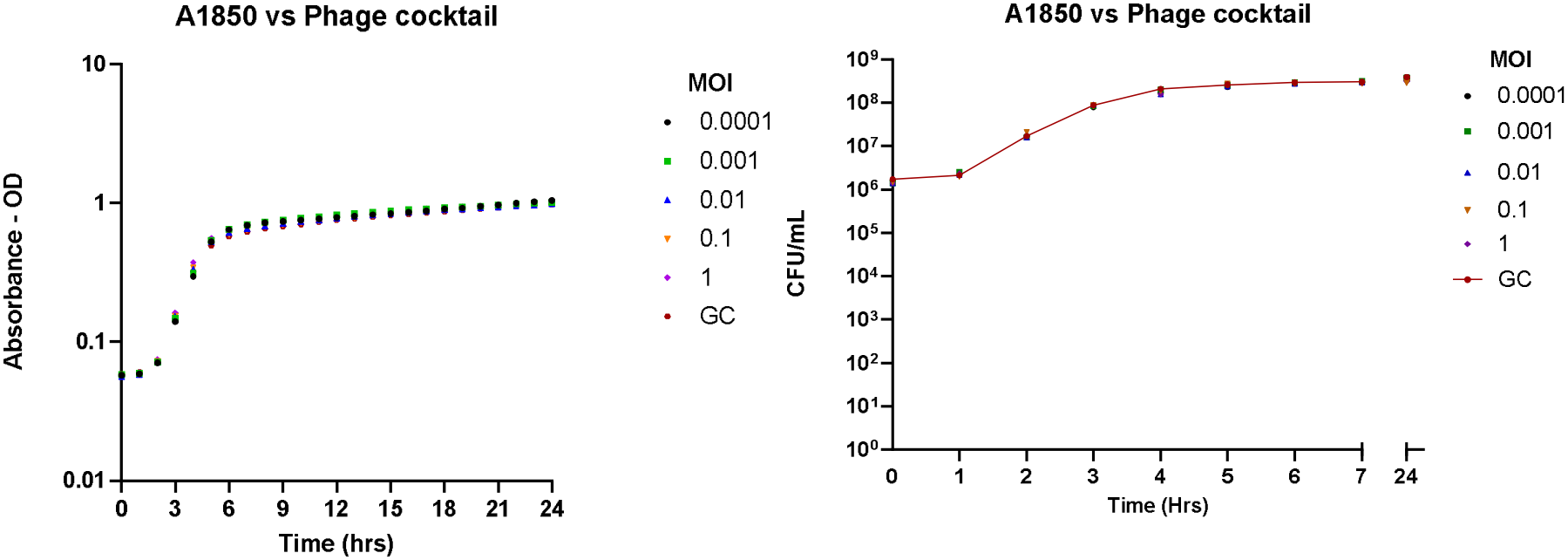
E. coli ESBL/OXA-48 A1850 vs Phage E.coli cocktail via two different TKC methodologies, IC (OD) and CFU enumerations. MOI range of 0.0001-1, as well as growth control (GC) assessed.

Raw data can be found in supplementary materials S1-4 graphs; all simulations were performed in triplicate.

Figure 3 demonstrates that this phage cocktail, solitarily or in combination with meropenem, does not greatly deviate bacterial bioburden from growth control. This finding is in-line with phage-meropenem static assays but not PMIC data. We categorise this as indifferent interaction due to lack of merit in changing of dosing strategy.

**Figure 3.**
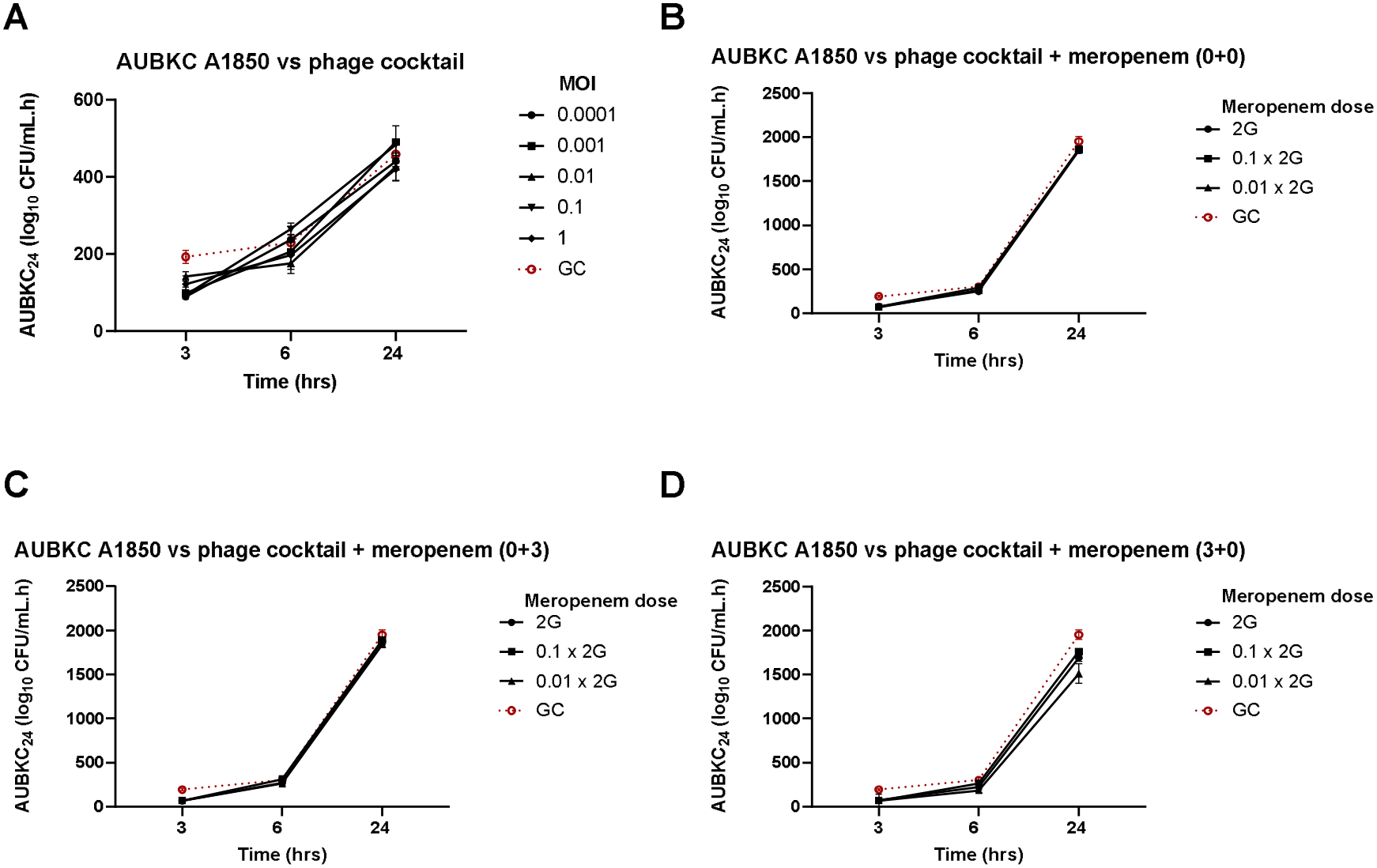
Cumulative area under bacterial kill curve data (AUBKC) of A1850 versus phage E.coli cocktail for IVM 24-hour simulations. Meropenem dosed at therapeutic (2G) and subtherapeutic (0.1x 2G, 0.01x 2g) concentrations of the antimicrobial at q8h dosing interval. (a) Phage dosed bolus at 0 hrs (simulation start). (b) A1850 vs phage and meropenem simultaneously dosed bolus at 0 hrs (c) Phage dosed bolus at 0 hrs, meropenem at 3 hrs. (d) Phage dosed bolus at 3 hrs, meropenem at 0 hrs.

Figure 4 illustrates that both tested TKC strategies elicit phage cocktail exposure response relationships relative to MOI and intended endpoints. E.g. at MOI 1, rapid kill at hour three and regrowth hour twenty-four. We categorise this as a positive interaction.

**Figure 4.**
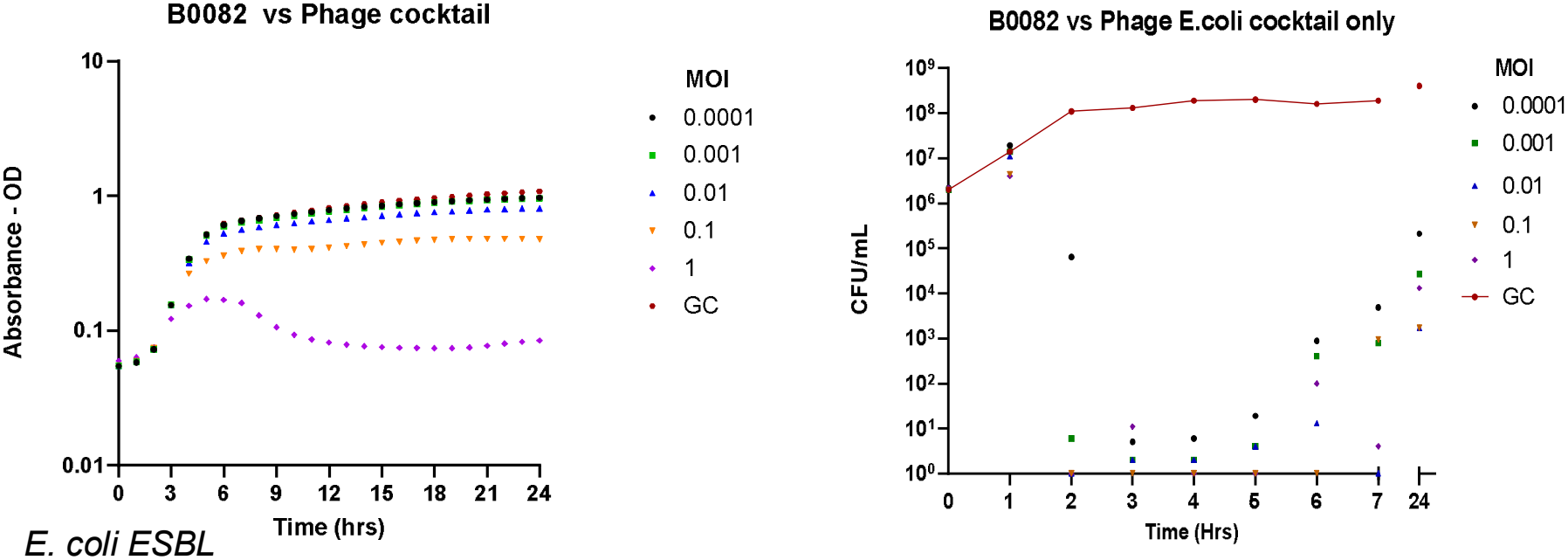
E. coli ESBL B0082 vs phage cocktail via OD and CFU evaluation. Similarities between OD and CFU TKC may be drawn. MOI range of 0.0001-1 as well as growth control (GC) assessed.

Typically, antibiotic pharmacodynamic index drivers (Cmax, T>MIC or AUC/MIC ratio) can be established by dose ranging experiments followed by dose fractionation experiments, all performed within a twenty-four-hour period (Minichmayr et al., 2022). However, similar experiments cannot be performed directly due to the replicating nature of phage and lack of *in vivo* or human pharmacokinetics information (which is inversely proportional to antibiotic data). Nevertheless, information regarding dosing frequency can be obtained by altering phage dosing regimens over a longer period(seventy-two hours in this instance).

Increased phage dosing (interval Q24H) with doses administered at 0, 24 hours and 0, 24 and 48 hours reduces bacterial bioburden in comparison to single dose administration at T0 (Figure 5a). Further improvements in bacterial reduction may be enhanced by modifying phage dosing frequency and timing of subsequent doses (Figure 5b).

**Figure 5.**
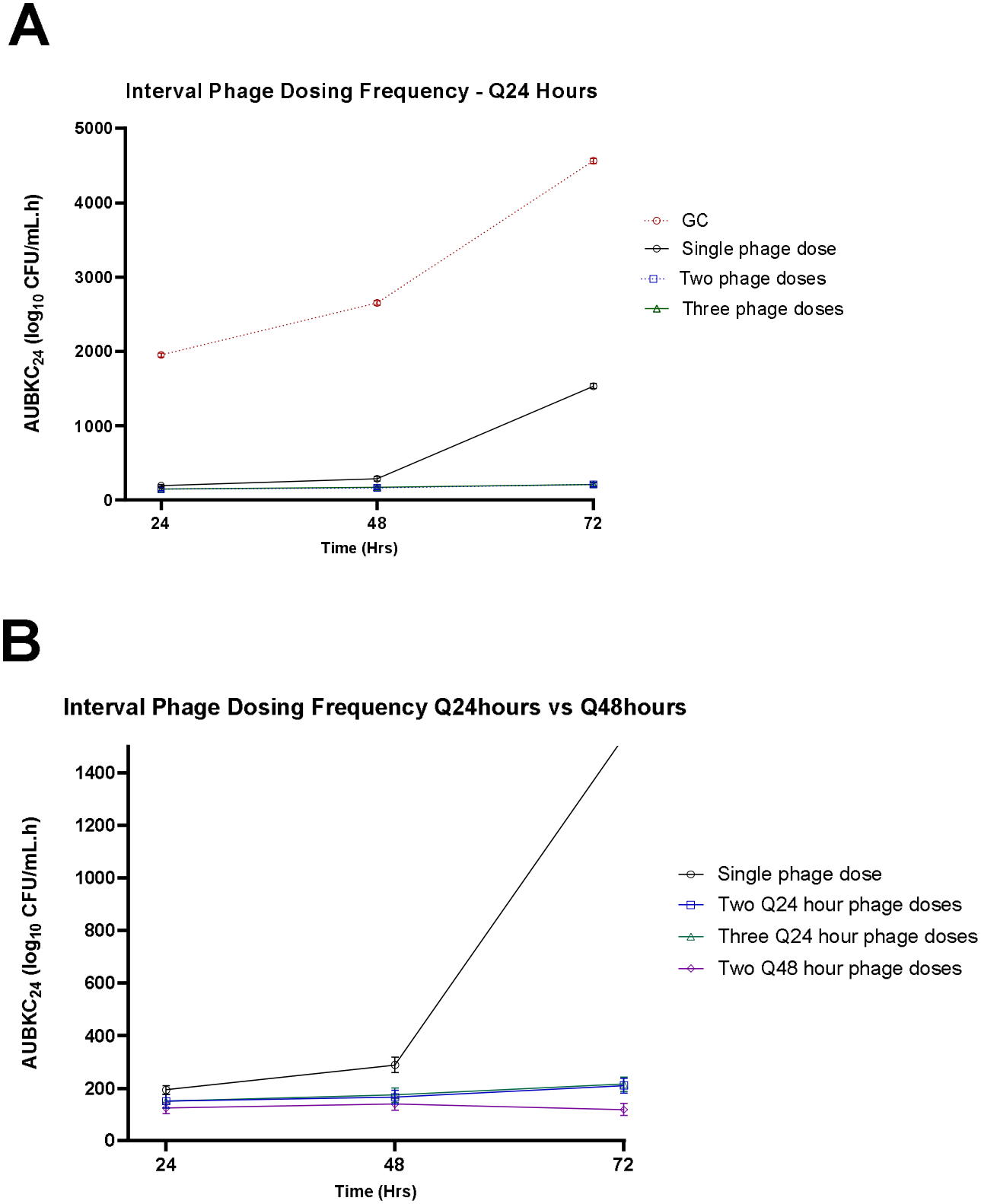
B0082 vs E. coli phage cocktail IVM area under the bacterial kill curve (AUBKC) interaction data. (a)Phage bolus dosing frequency ranged from a single dose to multiple doses, with Q24H interval dosing meaning phage was administered at 0, 24 and 48 hours relative to initial phage testing point. (b) demonstrates single phage dose at 0 hours. Interval Q24H doses at 0 and 24 hours, and three interval Q24H doses at 0, 24 and 48 hours. Interval Q48H phage dose at 0 hours and 48 hours. Graphs 5a and 5b share the same growth control (GC) presented in graph 5a, omitted in graph 5b due to log scale obfuscation of data.

Phage and antibiotic combinations represent a promising therapeutic strategy by exploiting energetically taxing antibiotic and phage defence mechanisms, which can be evaluated using the *in vitro* modelling system. Applications of combined therapies could improve bacterial clearance, extend the spectrum of action or suppress resistance development (Figure 6). Optimisation of the bacterium-phage ratio is critical for achieving such therapeutic success.

Figure 6a indicated that meropenem monotherapy at this exposure did not prevent bacterial regrowth. Whilst single phage dose alone demonstrated efficacy, keeping bacterial density relatively low in comparison to the growth control, this effect may not be sustained if the simulation was extended further. Leading to other dosing regimens being explored. Figure 6b demonstrated a combination of a single phage dose and meropenem dose at 8 hrs continued at Q8H resulted in a significant bioburden decrease over 72 hours. Dose response is evident; however, increased bacterial kill is preserved even at subtherapeutic meropenem levels. Figure 6c further demonstrates that bacterial kill can be enhanced by interval Q48H phage dosing. Notably, there is little variation between endpoint bacterial bioburden when sub therapeutic doses are paired with Q24H dosing. Interval Q48H phage dosing paired with meropenem demonstrate no significant difference between endpoints irrespective of antibiotic concentration. However, a significant difference has been observed between average single phage dose combined with meropenem and average interval dosing Q48H combined with meropenem which also was irrespective of antibiotic concentration. (Figure 6c for bacterial bioburden and supplementary table S4 for statical analysis.

**Figure 6.**
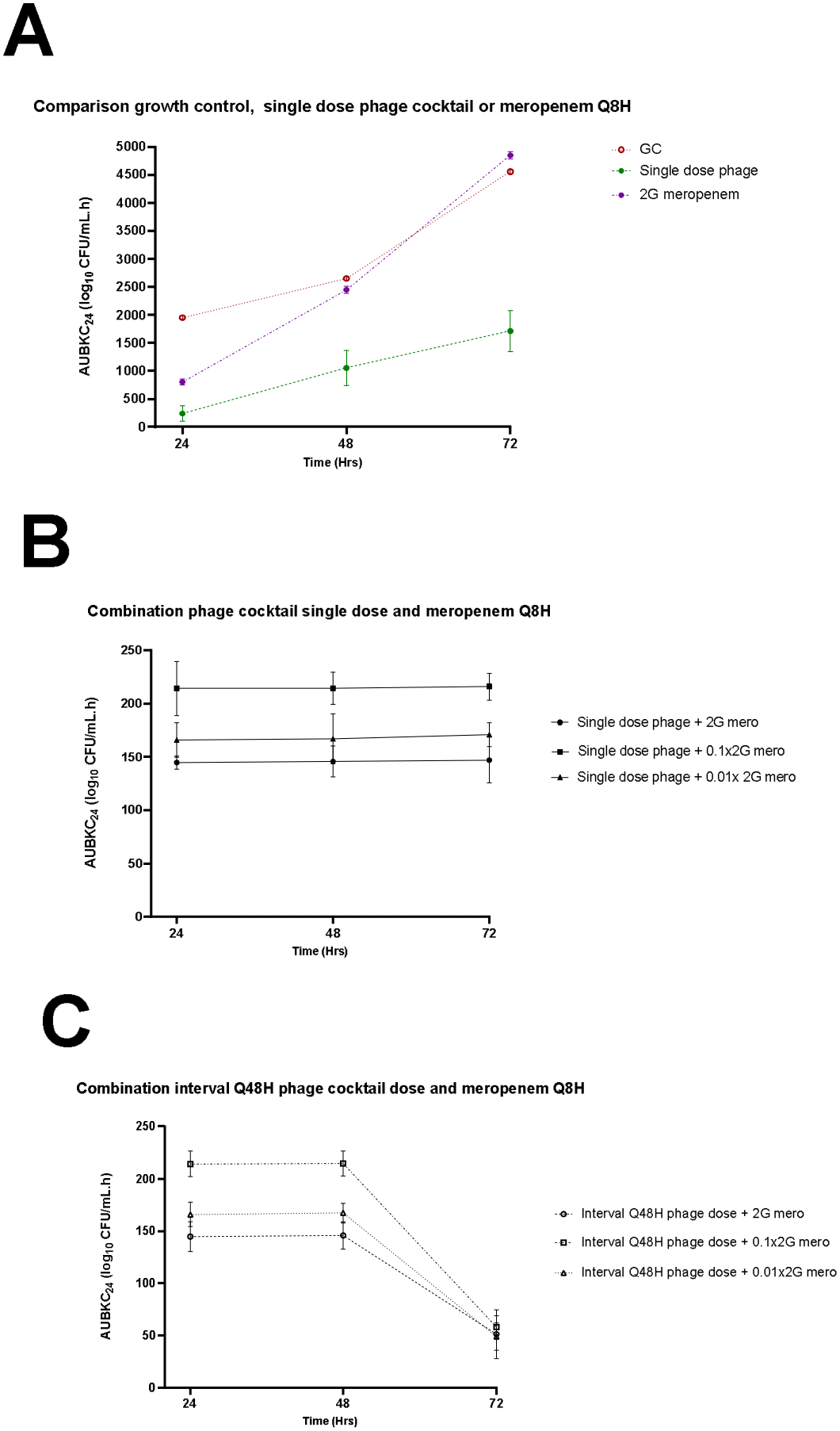
Effects of various dosing strategies versus E. coli ESBL B0082. (a) Individual phage (0 hrs) or meropenem (Q8H) dosed at 0 hours versus growth control. (b) Phage dosed at 0 hours (simulation start); meropenem dosed 8 hours post simulation start, thereafter dosed Q8H. (c) Phage dosed at 0 hours and 48 hours; meropenem dosed at 8 hrs, Q8H thereafter. Dosing regime found in Supplementary materials diagram S1.

**Figure 7.**
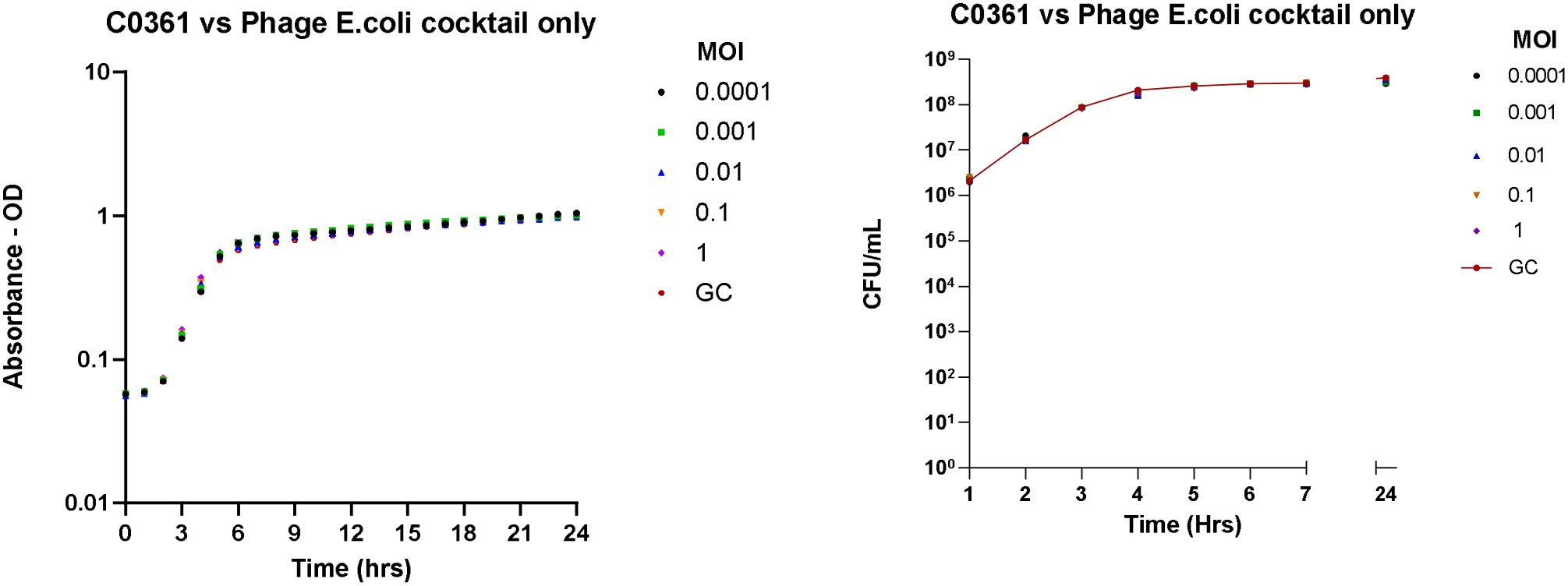
“Potentially antagonistic” phage interactions with E.coli C0361. Two TKC methodologies, OD and CFU enumerations. MOI range of 0.0001-1 and growth control (GC).

Previous simulations in this manuscript have focused on interactions which indifferent and positive interactions; the following experiments emphasise the importance of administration order and identification, as presumed neutral interactions may have antagonist effects. C0361 demonstrated “potentially antagonistic” interactions.

The addition of phage *E. coli* cocktail for C0361 had no effect regardless of MOI, in keeping with A1850. This implied the phage cocktail would not be effective as a primary treatment; its potential as an adjunct to antibiotics was assessed instead. An absence of effect on bacterial density does not by itself distinguish failure of infection from infection without productive replication, or from killing followed by (Abedon, 2025)

Figure 8 illustrates the dynamic nuances of combining phage cocktails and antimicrobials. While this phage-antibiotic combination has potential to reduce bacterial bioburden, it may also lead to regrowth of certain subpopulations. We believe that this phenomenon is driven by two key factors: antibiotic concentration at the site of infection and timing of phage or antibiotic administration. Figure 8a, shows growth control for comparison with other dosing regimens. Figure 8b underscores the critical role of the correct antibiotic concentration at the site of infection during antibiotic monotherapy. Simultaneous administration of phage cocktail and meropenem shown in Figure 8c reduces AUBKC at the clinical standard dose and a 10^th^ of a dose of meropenem. Figure 8d and 8f reveal that sequential dosing of phage and antibiotics may further reduce bacterial burden at extreme sub-therapeutic meropenem doses requiring deeper investigation to prove such hypothesis. However, caution is recommended, as Figure 8e shows a scenario where antagonistic effects were observed with the combination therapy, this appeared to be timing dependant and warrants further characterisation regarding intended treatment context, these explanations remain hypotheses.

**Figure 8.** C0361 IVM AUBKC versus meropenem Q8H and phage cocktail bolus dosing orientation. (a) Growth control. (b) C0361 vs meropenem dosed at 0 hrs, Q8H thereafter. (c) Simultaneous dosing of phage and meropenem Q8H from 0 hrs. (d) Phage dosed at simulation start (0hrs); meropenem at 1 hr, followed by Q8H dosing. (e) Phage dosed at 0 hrs; meropenem at 3 hrs thereafter Q8H. (f) Phage dosed at 3 hrs; meropenem at 0 hrs thereafter Q8H. 24-hour simulation duration. Dosing regime found in Supplementary materials diagram S2

Overall, these simulations emphasise the need to introduce dynamic modelling systems alongside basic pharmacodynamic evaluations to guide treatment strategies with phage.

## Discussion

Unlike standard MICs (which have proven translatability for drug discovery and clinical practice), we have concluded that phage minimum inhibitory concentrations do not consistently align with outcomes in more complex evaluation systems (Magréault et al., 2022). A snapshot evaluation system could be misleading and should not be used as the sole predictor of efficacy. This discrepancy could stem from: a small volume of culture vessels used in MIC assays, the relatively low volume of bacteria, and the limited nutrient medium. In our observations, phage MICs may appear promising, but initial *in vitro* model data (CFU/mL) suggested negative outcomes (A1850). This could be attributed to a large initial phage burst size, which may falsely imply continued efficacy.

Conversely, B0082 appeared to have poor efficacy when assessed using phage MICs. However, both basic and complex pharmacodynamic evaluations (Figures 4 and 5) demonstrated that the phage cocktail could reliably reduce its bioburden. Efficacy was enhanced by adjusting frequency and timing of phage cocktail administration. When positive interactions between phage and bacteria are observed from a pharmacodynamic perspective, combination of meropenem and this phage cocktail improves the therapeutic outcomes (Figure 6). This is an important factor to establish when assessing novel therapies, as maximising benefit must be carefully balanced with potential risk (Curtin & Schulz, 2011).

Categorisation of phage-bacterial interactions is particularly important as it provides a robust metric for phage therapy success likelihood (alone or in combination). Isolate C0361 is a prime example to highlight the importance of utilising more complex systems to avoid potential antagonistic outcomes. Interaction category should inform how a candidate is characterised, not whether it is progressed. C0361 makes the point: a cocktail with no measurable activity alone produced useful combination activity under some schedules and antagonism under others, so excluding it on the basis of a neutral static categorisation would have discarded both findings. We therefore recommend that neutral and potential antagonist candidates undergo further characterisation in the intended treatment context, with particular attention to the order and timing of administration, rather than being removed from the pipeline.

Positive categorisation should be advanced to more complex modelling systems for phage cocktail evaluation. Where optimum phage parameters can be established, which can include site-specific phage concentration, frequency and duration of therapy for phage only therapy.

Within the positive categorisation, phage and antibiotics can be combined, where static interactions are useful as a screening assay to determine beneficial phage-antibiotic interactions. This combination methodology should be carefully partnered with at least one pharmacodynamic system. Adapting in vitro model systems, particularly by incorporating more complex and realistic designs will enable more informed, data-driven decisions about phage-antibiotic combinations. This approach considers critical factors such as; bacterial physiology, resistance mechanisms, mechanistic pairings. We believe that these factors will facilitate the identification of viable dosing strategies, reducing the overall dependence on antibiotics. This strategy supports antimicrobial stewardship but also contribution to long-term protection, efficacy, extension of spectrum of action of both existing and novel therapies.

Phage therapy for human use does not necessarily require bespoke (custom-made) formulations, although the ability to design tailored therapies remains a valuable option. Instead, predefined phage cocktails can be developed and deployed, provided their coverage and activity against the target bacterial population are rigorously established. We have begun to demonstrate this by this established three-phage cocktail used in this study but acknowledge more clinical bacterial isolates should be studied to confirm these findings.

Key takeaways from these data are that regardless of the phage therapy route taken, the activity of the phage preparation must be validated dynamically prior to the intended clinical context. Advances in dynamic modelling systems will help bridge the gap and has been demonstrated by the adaptability of dilutional model system described in this manuscript. Such systems can be further refined to incorporate biofilm dynamics (Attwood et al., 2026) or to mimic site-specific mechanisms, such as in vitro bladder models (Abbott et al., 2018). These systems offer significant advantages over in vivo modelling studies as they allow: the tracking of bacterial and phage population evolution under phage only or phage-antibiotic combination exposures for an extended period of time, avoids ethical concerns associated with animal testing, and helps prevent the development of resistance by bacterial population monitoring and adaptive strategies. Thus, highlighting the ability to offer a scalable and adaptable framework for assessing phage cocktail candidates. This template can be applied to other bacterial species, phage cocktails and antibiotic combinations.

## Conclusions

Phage pharmacokinetics and pharmacodynamics remain vastly understudied and while we acknowledge that *in vitro* modelling systems cannot answer all questions, nevertheless, we have an opportunity to fill the gaps within phage research by applying structure to interpret often complex and variable outcomes. This pipeline could help transform inconsistent findings into clear, actionable insights where predictability is enhanced and evidence-based decisions are used to inform clinical trial design. Applying a structured and adaptable approach to the progression of phage candidates should help generate the kind of evidence regulatory authorities require, the data presented in this manuscript primarily establishes this approach. Which has only been achievable by approaching phage evaluation with a different lens.

## Transparency declarations

MA, PS and APM holds research grants/activities with Merck, Shionogi, InfectoPharm, GSK, Roche, BioVersys, VenatoRx Pharmaceuticals, iFAST, Technomede, Oxford Drug Design, JPIAMR and NIHR; APM provides consultancy advice to Shionogi, Roche, Bicycle Therapeutics and BioVersys. All other authors declare no competing interests

