## Supplemental for "Bridging the gap between phage research and clinical application: Phage - dynamic entities through a static lens"

Supplementary data

Table S1 – Antibiograms for clinical strains

| Antibiogram | *E. coli* | | |
| --- | --- | --- | --- |
|  | A1850 | B0082 | C0361 |
| co-amoxiclav | R | R | R |
| ceftazidime | R | R | S |
| ciprofloxacin | R | S | R |
| ceftriaxone | R | R | R |
| cefuroxime | R | R | R |
| ertapenem | R | S | S |
| gentamicin | R | S | S |
| meropenem | R | S | S |
| co-trimoxazole | R | R | R |
| piperacillin/tazobactam | R | R | R |
| amoxicillin | R | R | R |
| amikacin | R | S | S |
| aztreonam | R | R | R |
| cefixime | R | R | R |
| cefepime | R | R | R |
| tigecycline | S | S | S |
| tobramycin | R | S | S |

Graph S1 – Neutral interactions between A1850 and phage *E. coli* cocktail and meropenem at various concentrations.

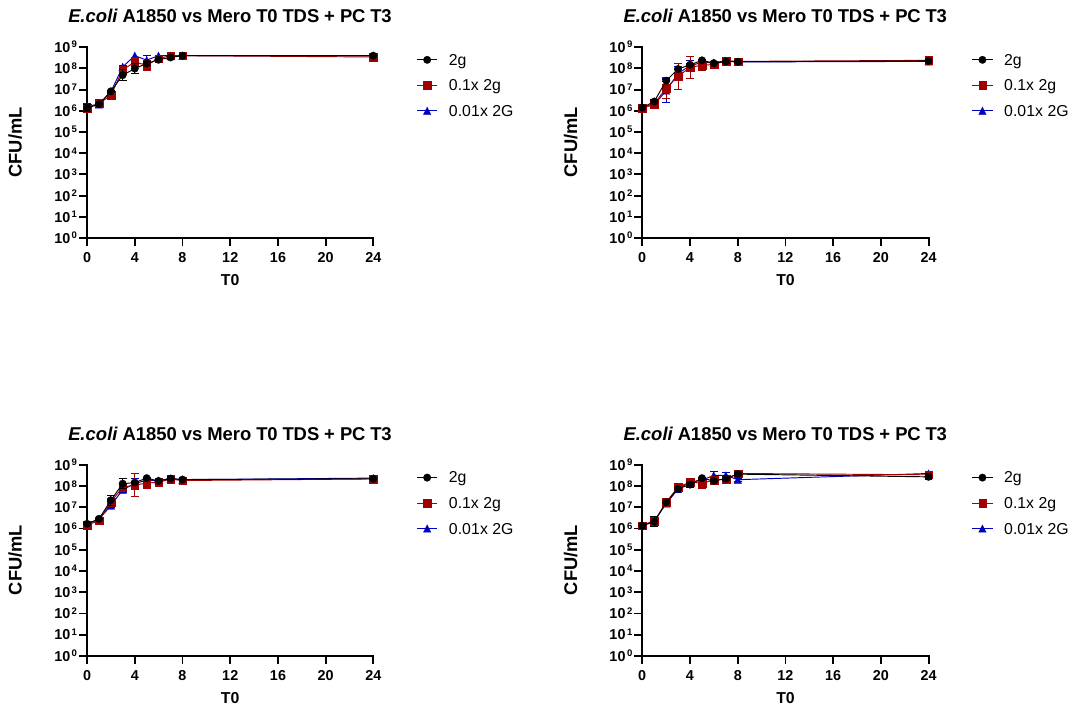

Graph S2 – IVM CFU/mL raw data B0082 increasing phage dose frequency

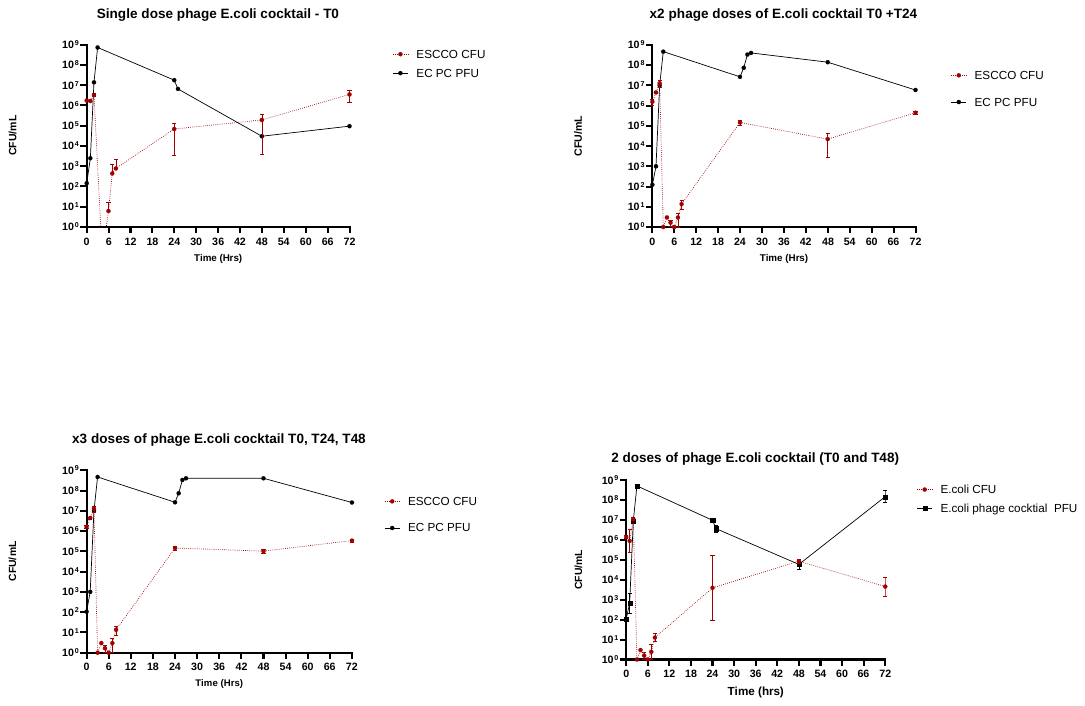

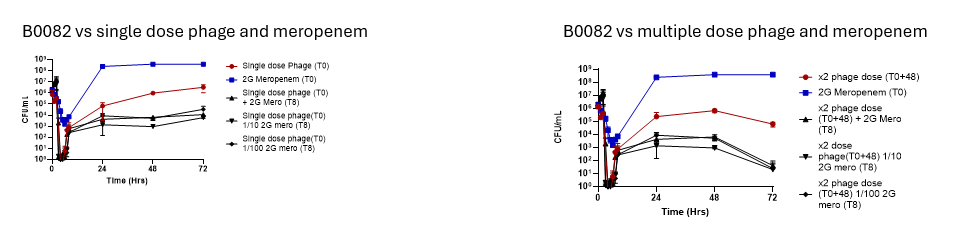
Graph S3 – IVM CFU/mL raw data B0082 combination meropenem and single phage dose. and increased phage dosing frequency

Graph S4 – IVM CFU/mL raw data C0361 combination meropenem and single phage administration

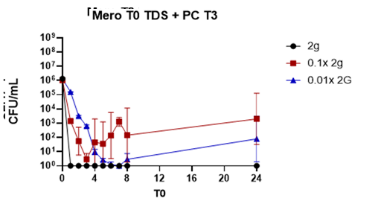

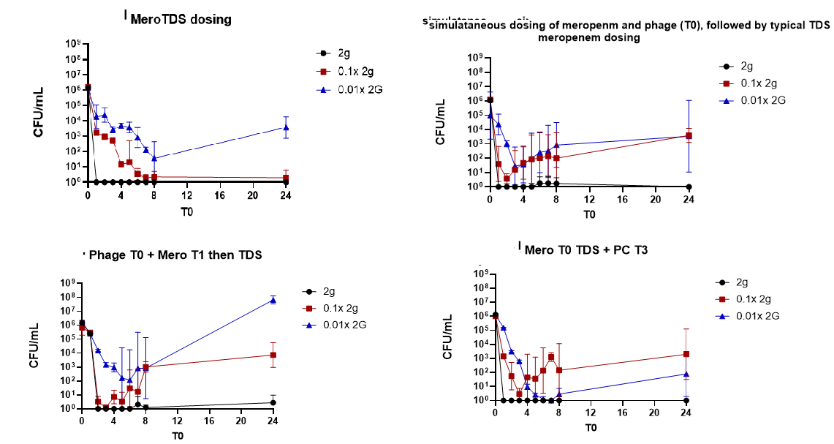

Graph S5 - TKC Phage PK via EOP

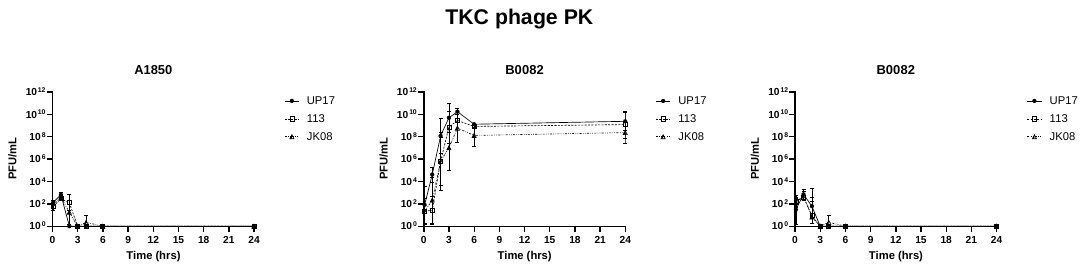

Graph S6 - IVM A1850 and B0082 Phage PK via EOP

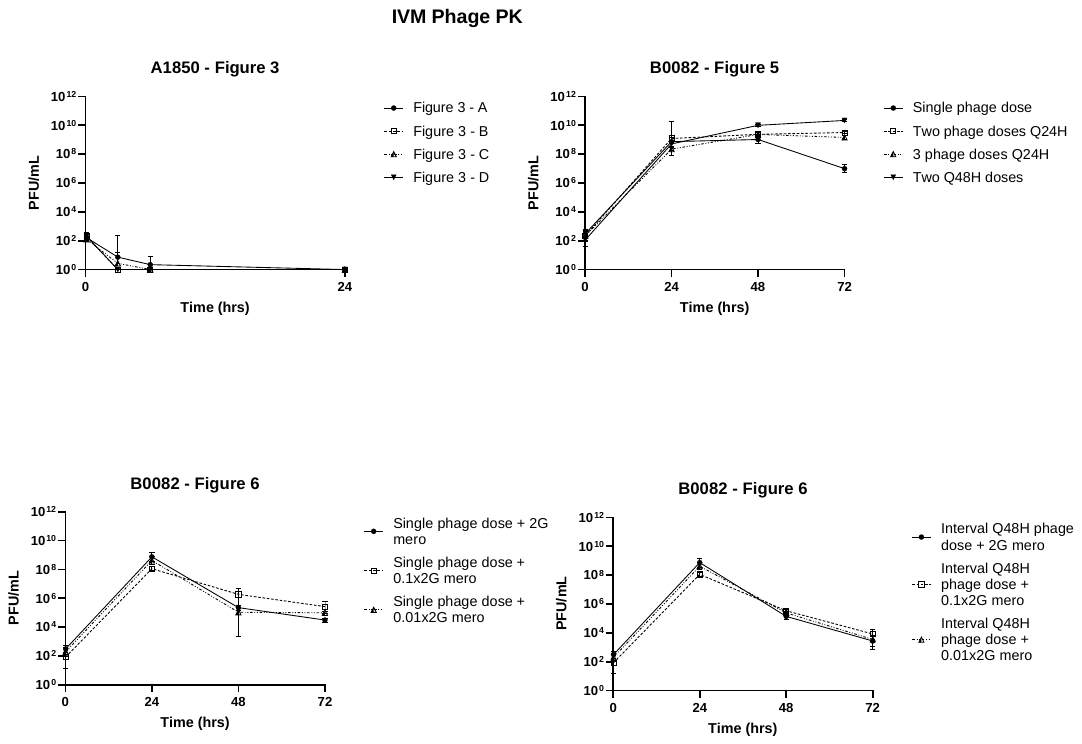

Graph S7 - IVM C0361 Phage PK and EOP

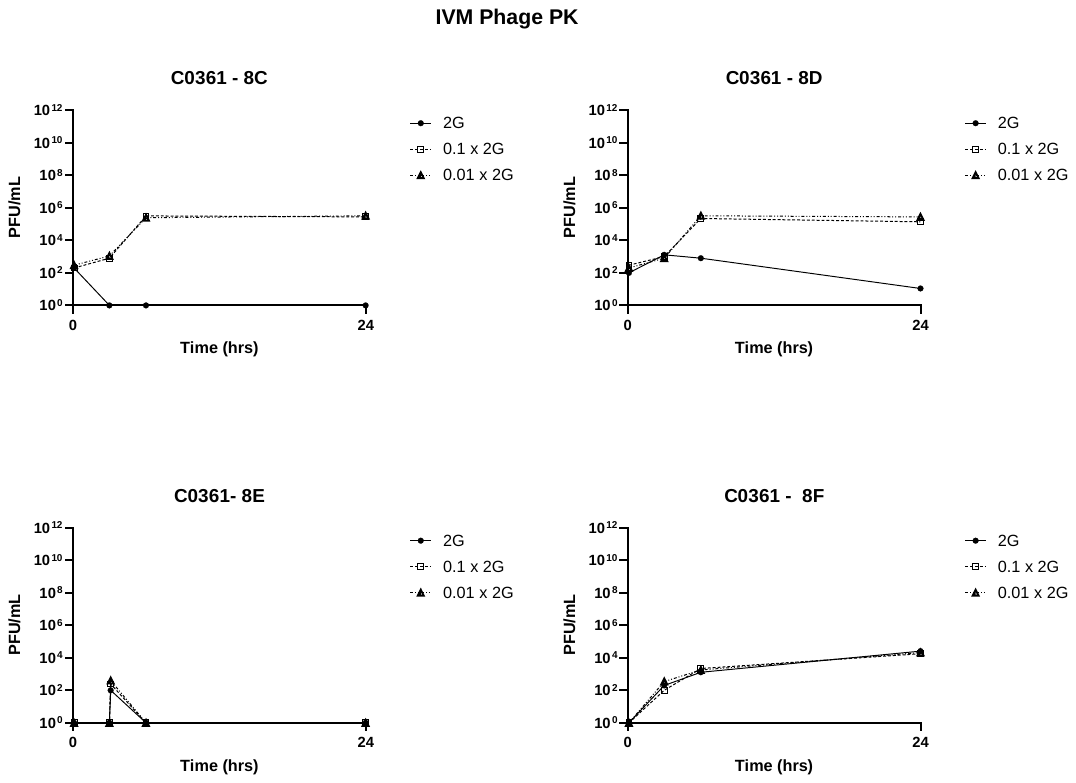

Table S2 – Figure 3 A1850 statistical data

| 3A - Phage only | | |
| --- | --- | --- |
| Phage only statistical analysis | | |
| Test details | Adjusted P Value | Summary |
| Gc vs. 1 | 0.4378 | Non-significant |
| Gc vs. 0.1 | 0.7857 | Non-significant |
| Gc vs. 0.01 | 0.5749 | Non-significant |
| Gc vs. 0.0001 | 0.6133 | Non-significant |
| Gc vs. 0.0001 | 0.9253 | Non-significant |
| 3B - Phage and meropenem | | |
| Simultaneous dosing (0+0) | | |
| Test details | Adjusted P Value | Summary |
| Gc vs. 2G | 0.0741 | Non-significant |
| Gc vs. 0.1 x 2g | 0.0534 | Non-significant |
| Gc vs. 0.01 x2G | 0.1077 | Non-significant |
| 3C - Phage and meropenem | | |
| Phage first and meropenem second dosing (0+3) | | |
| Gc vs. 2G | 0.7965 | Non-significant |
| Gc vs. 0.1 x 2g | 0.992 | Non-significant |
| Gc vs. 0.01 x2G | 0.7857 | Non-significant |
| 3D - Phage and meropenem | | |
| Phage first and meropenem second dosing (3+0) | | |
| Gc vs. 2G | 0.067 | Non-significant |
| Gc vs. 0.1 x 2g | 0.1322 | Non-significant |
| Gc vs. 0.01 x2G | 0.0465 | Significant |

Table S3 - Figure 5 - B0082

| Comparison to GC | | |
| --- | --- | --- |
| Test details | Adjusted P Value | Summary |
| GC vs. single dose | <0.0001 | Significant |
| GC vs. 2x Q24H | <0.0001 | Significant |
| GC vs. 3x Q24H | <0.0001 | Significant |
| GC vs. 2x Q48 hour | <0.0001 | Significant |
| Comparison to single phage dose | | |
| Test details | Adjusted P Value | Summary |
| single dose vs. 2x Q24H | <0.0001 | Significant |
| single dose vs. 3x Q24H | <0.0001 | Significant |
| single dose vs. 2x Q48 hour | <0.0001 | Significant |
| Comparison between multiple doses | | |
| Test details | Adjusted P Value | Summary |
| 2x Q24H doses vs. 3x Q24H doses | 0.9681 | Non-significant |
| 2x Q24H dose vs. 2x Q48H hour doses | 0.0211 | Significant |

Table S4 – Figure 6 -B0082

| 6A - Comparison to GC | | |
| --- | --- | --- |
| Test details | Adjusted P Value | Summary |
| GC vs. Single dose phage | 0.0089 | Significant |
| GC vs. Meropenem 2G Q8H | 0.0105 | Significant |
| 6A+B Comparison to single phage dose | | |
| Test details | Adjusted P Value | Summary |
| Single dose phage vs single dose phage + 2G meropenem | 0.0369 | Significant |
| Single dose phage vs single dose phage + 0.1x2G meropenem | 0.0401 | Significant |
| Single dose phage vs single dose phage + 0.01x2G meropenem | 0.0379 | Significant |
| 6B Comparison to each other | | |
| Single dose phage + 2G meropenem vs single dose phage+ 0.1x2G meropenem | 0.0302 | Significant |
| Single dose phage + 2G meropenem vs single dose phage+ 0.01x2G meropenem | 0.3082 | Non-significant |
| single dose phage+ 0.1x2G meropenem vs single dose phage+0.01x2G meropenem | 0.1088 | Non-significant |
| 6C Comparison to each other | | |
| Interval Q48H phage dose + 2G meropenem | 0.8808 | Non-significant |
| Interval Q48H phage dose + 0.1x2G meropenem | 0.9873 | Non-significant |
| Interval Q48H phage dose + 0.01x2G meropenem | 0.6338 | Non-significant |
| 6C Comparison average single dose vs interval Q48H dose | | |
| Interval Q48H phage dose + 2G meropenem | 0.0011 | Significant |

Diagram S1 – Dosing pattern of simulations in Graph 6, for clarity phage = green squares, meropenem = blue squares

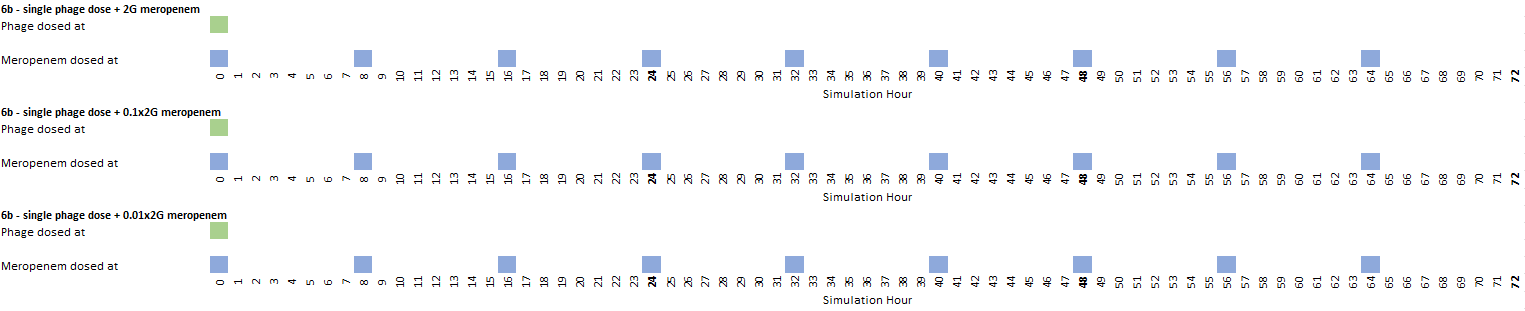

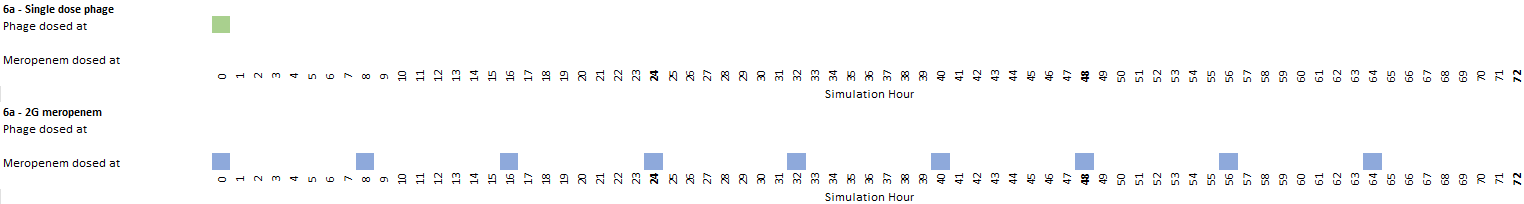

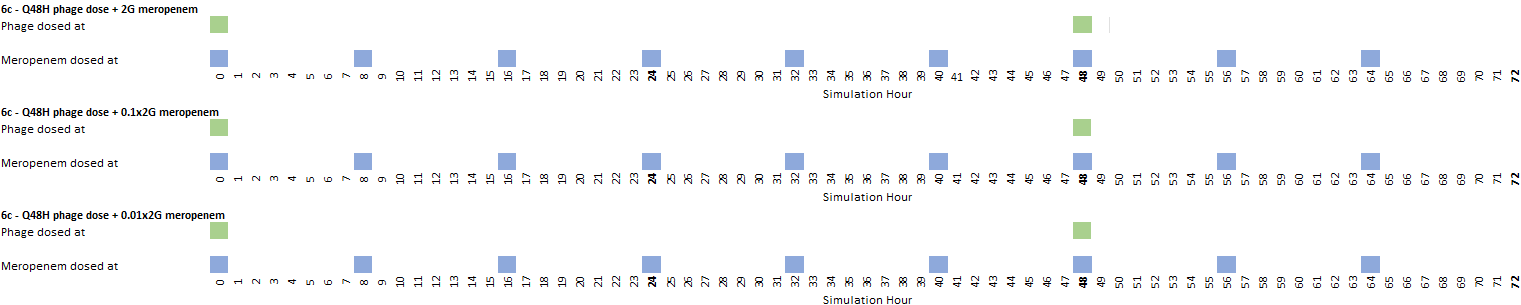

Diagram S2 – Dosing pattern of simulations in Graph 8, for clarity phage = green squares, meropenem = blue squares

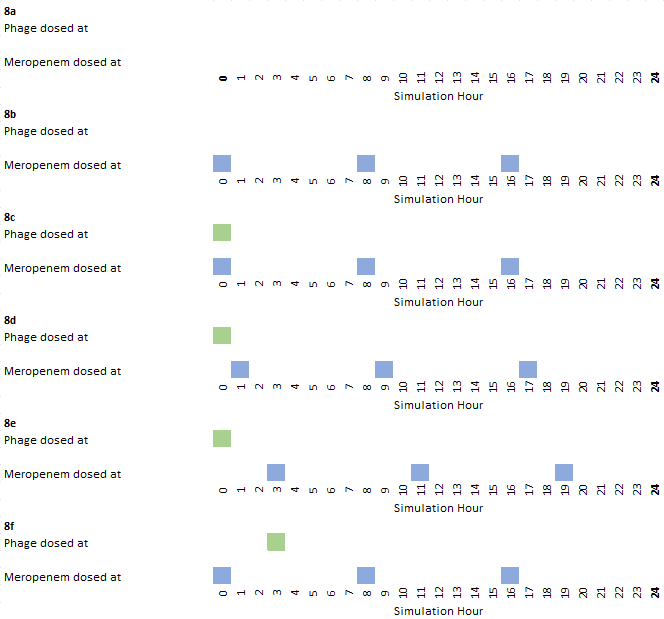
